# Experimental Data-Driven Deep Learning for Phase Aberration Correction in Transcranial Ultrasound Localization Microscopy

**DOI:** 10.64898/2026.12.10.772999

**Authors:** Murong Yi, Zhe Huang, Yike Wang, Dongliang Yan, YiRang Shin, Matthew Lowerison, Pengfei Song

## Abstract

Ultrasound localization microscopy (ULM) is an emerging technique for tissue microvascular imaging that provides a combination of imaging depth and resolution. However, due to the presence of the skull that introduces severe phase aberration, the application of transcranial ULM (tULM) imaging is currently restricted. Phase aberration correction (PAC) has been a longstanding problem and many conventional PAC methods are computationally expensive to implement for distributed PAC, while recent deep learning (DL)-based PAC approaches are prone to domain shift due to differences between training data and *in vivo* data, as *in vivo* training data is hard to acquire, leading to suboptimal *in vivo* performance. This study presents a novel training strategy to improve the generalizability of DL PAC by using realistic experimental microbubble (MB) data acquired under real skull for training. *In silico, ex vivo* and *in viv*o studies were conducted to test the performance of the new training strategy. *In silico* and *ex vivo* imaging results show a reduction in lateral and axial MB full width at half maximum of 14% and 15% *in silico* and 8% and 11% *ex vivo* after DL PAC. *In vivo* experiments in mouse brain across different age groups (12, 14 and 16 weeks) demonstrate the proposed DL PAC produced high-fidelity cerebral vascular structure and flow velocity images. Fourier ring correlation showed a mean 7.6% improvement (up to 11%) in ULM resolution, with fewer apparent spurious tracks in velocity map. Overall, this study provides a promising approach for training learning-based PAC in tULM imaging.

## INTRODUCTION

Imaging cerebral vasculature is critical for the diagnosis and monitoring of neurological disorders such as Alzheimer’s disease, stroke, and glioblastoma [1], [2], [3]. In practice, computed tomography angiography (CTA) [4] and magnetic resonance angiography (MRA) [5] are widely used clinical modalities for cerebrovascular imaging. However, CTA involves ionizing radiation, and MRA is costly, time-consuming, and contraindicated for patients with certain implants. These factors limit the suitability for repeated, or longitudinal studies using CTA or MRA. In contrast, ultrasound imaging promises safe, real-time, non-invasive, and cost-effective alternative to CT and MRI, but transcranial applications of conventional ultrasound imaging are fundamentally limited by the skull. The skull introduces substantial acoustic attenuation and phase aberration which severely deteriorates the penetration and resolution of transcranial ultrasound [6], [7]. Acoustic attenuation through the skull can be alleviated using ultrasound contrast microbubbles (MBs) as in contrast-enhanced ultrasound (CEUS), which generate strong acoustic echoes and markedly enhance the visibility of blood flow. Nevertheless, conventional CEUS still suffers from skull-induced phase aberration, which disrupts coherent beamforming and consequently reduces the spatial resolution of the reconstructed images [7].

Building on the assistance of MB signals in CEUS, ultrasound localization microscopy (ULM) [8] localizes individual MBs and tracks their motion across consecutive frames. By accumulating MB trajectories over time, ULM can reconstruct detailed microvascular structures at sub-wavelength spatial resolution. However, skull-induced phase aberration [9] can still distort, broaden, or displace the MB point spread function (PSF) and reduce its signal intensity [10], which can in turn fragment MB trajectories and leave vessels blurred or incomplete in ULM images [7]. Consequently, despite its potential to provide high-resolution cerebral vascular imaging with greater safety, lower cost, and improved accessibility, the application of ULM to transcranial imaging remains limited to mostly animal studies that relied on craniotomy or skull thinning to avoid the aberration [8], [11]. Such invasive approaches are not generally applicable to clinical imaging on humans. In humans, ULM has so far been demonstrated in patients with a craniectomy window [12], or through the relatively thin temporal window, where the substantial effect of phase aberration still remains [7]. Therefore, skull-induced phase aberration remains a major barrier to the clinical translation of transcranial ULM, motivating the development of effective phase aberration correction (PAC) methods.

Numerous approaches have been proposed for PAC, including coherence-based methods that estimate aberration by maximizing similarity between channel signals, such as cross correlation-based correction [13], sum of absolute differences (SAD) correction [14] or based on speckle statistics such as speckle brightness correction [15] or nearest neighbor correction [16]. However, these PAC approaches initially relied on spatially invariant aberration profiles across the aperture, an assumption that usually breaks down in transcranial imaging due to the complex geometry and heterogeneous acoustic properties of the skull. Such approaches have been extended using isoplanatic regions [7] to calculate patch-wise aberration to achieve distributed correction, but also greatly increases the computational cost for ULM imaging due to the large amount of data (over 10,000 frames). Overall, distributed PAC is computationally expensive for these methods, raising the trade-off between PAC performance and efficiency.

As an alternative to coherence-based methods, physical model-based approaches formulate explicit forward models of acoustic wave propagation, typically assuming knowledge of the spatially varying sound speed (SoS) distribution. A representative example is the Eikonal equation, which describes the relationship between travel time and distributed sound speed under the high-frequency approximation of the wave equation and is commonly solved using the Fast Marching Method (FMM) [17] or iterative differential beamforming techniques [18] combined with tailored loss functions [19]. While these approaches account for spatial variations in sound speed and capture refraction effects, the accuracy of Eikonal model deteriorates in the presence of strong heterogeneities and sharp speed discontinuities, such as those introduced by the skull. Alternatively, inverse problem formulation [20] has aimed to improve modeling fidelity; however, such approach typically models the aberration as a unique phase screen that may not fully capture the aberrating effects of the skull.

Overall, both coherence and physical model-based methods are challenged by the complexities inherent to transcranial imaging, where the skull characteristics increase the problem complexity and computational cost. To achieve efficient PAC while preserving the fidelity, deep learning (DL) has emerged as an attractive alternative, as a trained network performs inference rapidly and DL has already been successfully applied to ULM processing [21]. For example, learning-based approaches have demonstrated improved ULM resolution by training neural networks on simulated aberrated data [22]. However, in most cases, phase aberration is simulated as using simplified aberration profiles or assumed statistical distributions, which may not adequately capture the complex, spatially varying nature of real skull-induced aberration. As a result, existing DL tools can suffer from domain shift when transferred to *in vivo* due to the lack of realistic training data. Although CT-derived sound speed maps have been used to model realistic propagation [23] without explicit assumptions, the model is only trained and evaluated simulated datasets and thus lacks validation in *in vivo* ULM experiments. Overall, because the model training is highly data-driven, lack of realistic training data can easily introduce domain shift which potentially leads to suboptimal *in vivo* performance for current deep learning PAC models in ULM imaging.

The reliance on simulation for supervised learning-based transcranial ULM correction resulted from the absence of large-scale, paired dataset with realistic aberration and known ground truth. While *in vivo* data contain realistic aberration, corresponding aberration-free ground truth images are unavailable, precluding supervised training. As a result, we intend to address this limitation by proposing an individual MB-level data synthesis framework which enables the training of a generative adversarial network that has robust phase aberration correction performance for *in vivo* ULM imaging. Realistic MB signals were experimentally measured through real mouse skulls, forming MB banks that store information about MB appearances at different locations with and without aberration. The pairwise aberration is thus stored without explicit assumptions on the distribution of MB appearances or parameters of simulation. These signals are used for data synthesis for the adversarial training of supervised network. This approach was evaluated using *in silico, ex vivo* and *in vivo* small animal model studies. The results demonstrate that the network trained via the proposed approach generalized to *in vivo* transcranial ULM imaging in mice of three age groups, improving MB localization accuracy, enhancing ULM spatial resolution, and revealing more complete vascular structures and flow velocity maps.

## Methodology

### MB Bank Construction

To generate training data with realistic spatially varying skull-induced phase aberration and known ground truth, the complex imaging process involving multiple MBs was decomposed into individual MB responses. This simplification allows precise control of MB locations and aberration patterns while preserving the characteristics of the resulting ultrasound signals. In ultrasound localization microscopy, isolated MBs act as point scatterers, whose ultrasound appearance (i.e., MB images) is given by the convolution between the PSF of the ultrasound imaging system and the MB location (assuming much smaller MB size than the ultrasound wavelength). For a linear, 2D imaging system, the MB image at a certain time instant is given by *I*_*a*_(*x, z*), which can be formulated as:

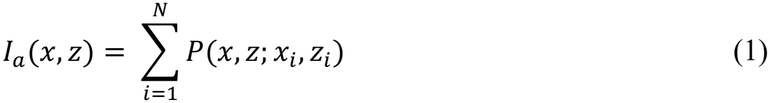

where N is the number of MBs per imaging frame, *x*_*i*_ and *z*_*i*_ is the location of the *i-*th MB, and *P*(*x, z*) is the MB image of a single MB centered at location (*x*_*i*_, *z*_*i*_), approximating the system PSF. *P*(*x, z*) typically expands multiple pixels in both lateral and axial dimensions because of the resolution limit of ultrasound (i.e., the spatial extent of *P*(*x, z*) is much bigger than the size of the MBs). Equation (1) indicates that an image of multiple microbubbles is fully determined by the MB locations (*x*_*i*_, *z*_*i*_) and the corresponding MB images *P* at those locations. As a result, a training data pair can be modeled as the summation of MB images at the same locations with and without aberration. Consequently, the concept of MB bank was inspired, which stores spatially varying MB images associated with different spatial locations that enables retrieval of MB appearances conditioned on a specific location. Let *B* denote the MB bank, which maps each spatial coordinate to the corresponding MB images. Given a spatial coordinate (*x*_*i*_, *z*_*i*_), an MB image *P*(*x, z*) is sampled from the corresponding bank:

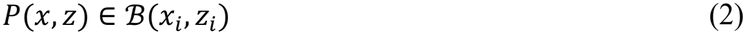

where each MB location (*x*_*i*_, *z*_*i*_) queries the MB bank to select an MB image *P*(*x,z*) for the query location. Combining Eqs. (1) and (2), exact spatial consistency between aberrated and ground truth images is ensured by using the same MB locations while drawing MB appearances from different banks. For each query location, a “clean” MB image and an aberrated MB image were drawn from respective banks (i.e., the ground truth MB bank and the aberrated MB bank) to construct a training pair.

As the schematic illustration of the workflow shown in Fig. 1(a), the following steps were taken to construct the MB banks:

**Fig. 1.**
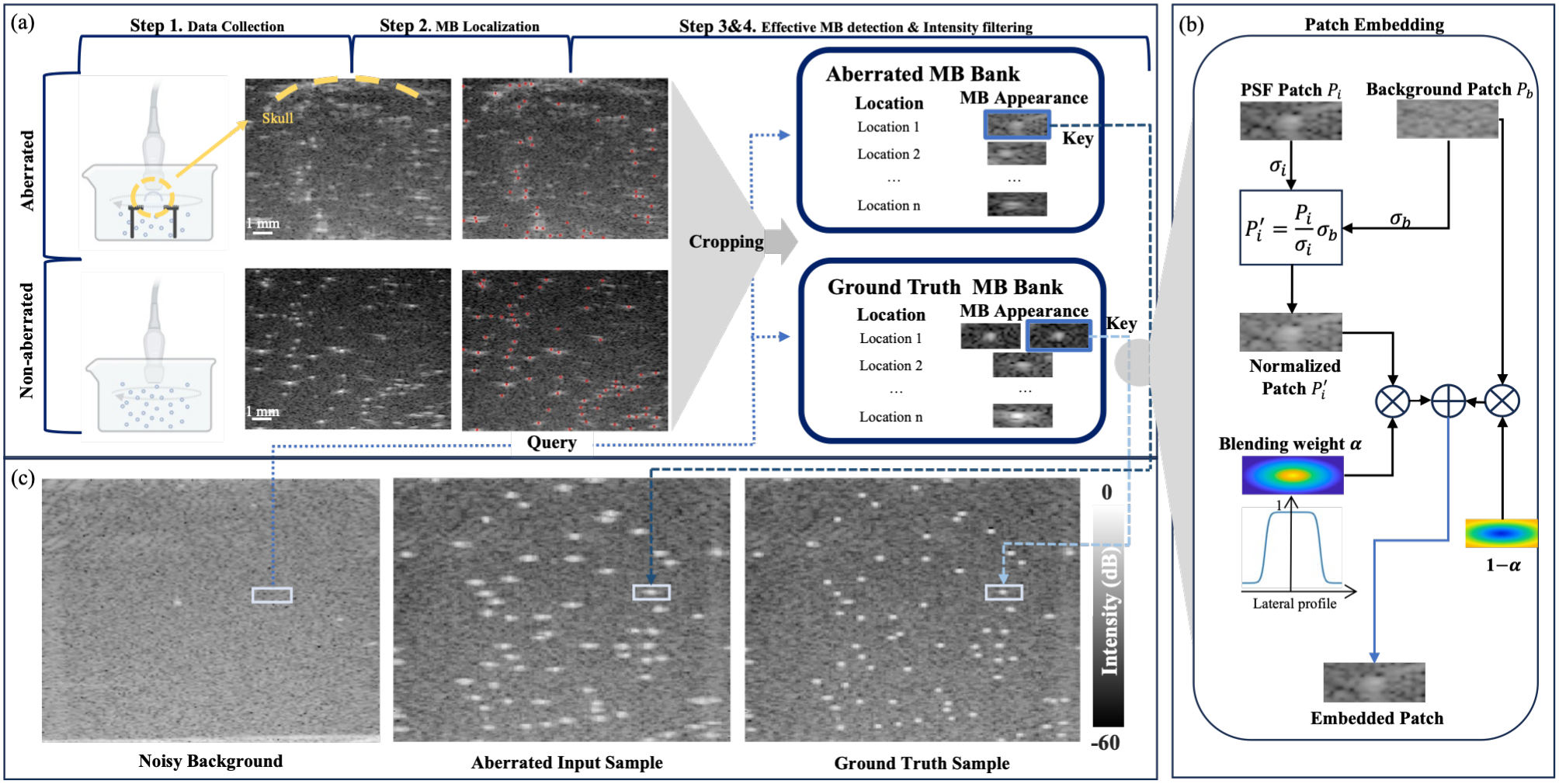
Overview of MB bank construction and training-data synthesis. (a) MB bank construction. Step 1: MBs were imaged in water without a skull (ground truth) and with *ex vivo* mouse skull (aberrated). Step 2: MBs were localized. Steps 3–4: effective MBs were cropped and stored by location with their MB images. (b) Embedding of an MB image into a noisy background using rescaling and alpha blending (c) Example training pair: noisy background, aberrated input and ground-truth target, in B-mode.

***Step 1***. Data collection: diluted MBs (Lumason) were imaged with compounding plane wave imaging with 5 angles (−2°, −1°, 0°, 1°, 2°) using a L22-14vX transducer and a Vantage NXT 256 system (Verasonics) in degassed water. The central imaging frequency was 15.625MHz. For aberrated MB bank construction, *ex vivo* mouse skulls (from mice of age 8, 12, and 16 weeks) were positioned between the ultrasound transducer and the MBs, secured by a custom-built 3D printed fixture. The transmit voltage was 6V (corresponding to a derated mechanical index (MI) of 0.06, assuming an attenuation coefficient of 0.3 dB/(cm·MHz)) without skull and increased to 20 V (MI = 0.21) with skull.

***Step 2***. MB localization: a weighted centroid method [24] was applied to localize the MBs. To suppress false detections, only localizations with a correlation coefficient with an MB response template greater than 0.65 were retained, and among these, the top 70% correlation values were preserved as valid MB locations (thresholds were empirically selected).

***Step 3***. Effective MB detection: An MB was considered effective if its appearance is not interfered by another MB, which means no other MB centers were present within a predefined cropping window centered at the target MB. The cropping window dimensions were determined from the measured axial and lateral FWHM distributions of all detected MBs, set to μ + 6σ (as reported in Table II) to avoid truncation while cropping, where μ and σ denote the mean and standard deviation of the corresponding FWHM measurements.

***Step 4***. Intensity cut-off: To further eliminate false positive detections, localized MBs with a central intensity (i.e., maximum value of *P*(*x,z*)) lower than a certain threshold in the B-mode image (from which the original MB patch was extracted) were discarded (−20 dB without skull and −25dB with skull).

Each MB was assigned to a location on a grid with λ/10 × λ/10 spacing covering 12mm × 10mm (lateral × axial), where λ is the wavelength. 708,423 locations were included in the ground truth MB bank, with 4.5 MB images per location on average. For the aberrated MB bank, due to the existence of the skull, MBs at certain locations were hard to detect due to the shadowing effect. As a result, 309,546 locations were recorded with average 4.5 samples per recorded location. Only locations with valid entries in both banks were used to construct paired training samples. This reduced the number of available pairs and excluded the most heavily shadowed regions but ensured that every pair shares the same location. Because paired images share their location, the network can learn the location-dependent aberration introduced by the skull.

### Data Synthesis

MBs were placed on a noisy background taken from scans of degassed water (no MBs, 15.625 MHz, 6 V), which provides realistic noise without assuming a noise distribution. For each training pair, the same background image was used for the aberrated input and the ground-truth target, so that the two images differ only in the embedded MB images. The aberrated MB bank was acquired at 20 V, whereas the water scans were acquired at 6 V, so the noise level inside an MB image can differ from the background. Each MB image *P*_*i*_ was therefore rescaled to match the background noise level:

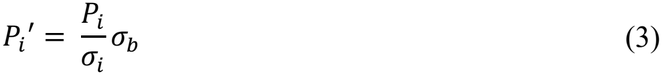

where *σ*_*i*_ and *σ*_*b*_ represent the standard deviation of the pixel values in the MB and noise patches, respectively. In addition, to prevent MB signal from inflating *σ*_*i*_, the bottom 75% of pixels with the lowest intensity were used to calculate *σ*_*i*_. This rescaling step preserves each MB’s contrast to noise ratio.

Additionally, since randomly drawn MB locations can lead to MB patch overlap, we used the alpha blending method [25] as shown in Fig. 1b. The output over the target patch region is given by *αP*_*i*_′+ (1 − *α*) *P*_*b*_, where *P*_*b*_ represents the background patch at that location, and α is the spatial weighting mask which is given by:

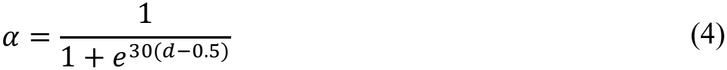

where *d* denotes the pixel-wise distance to the patch center normalized to half the patch diagonal length. α is close to 1 in the center of the patch, so MB structure is preserved while the outer region blends smoothly into the background. The same normalization and blending processes were applied to all the MB patches in both aberrated and non-aberrated banks, which ensures that only MB signal distribution was learned by the neural networks instead of intensity discontinuities or inconsistencies caused by the patching and blending process.

Data synthesis was performed through a query–key selection process. Each query corresponded to a randomly generated MB location. A query was accepted only if MB images were available at that location in both MB banks; otherwise, the query would be denied, and a new query would be generated. When multiple MB samples were available for a given location within a bank, one MB image was randomly selected to serve as the corresponding key. Selected MBs were not removed from the banks so the same MBs may be selected from certain locations in different imaging frames. This Query–Key procedure was repeated until a predefined number of queries was reached. The final training set has 44~95 MBs per image. An example training pair is shown in Fig. 1(c). Fig. 1 is displayed in B-mode for clarity, while the procedures (normalization and alpha blending) were applied to the I and Q components of the complex IQ data separately, and the network was trained on log-compressed data clipped to a −60dB noise floor.

### Network Architecture and Training Setup

The aberration correction network adopts the architecture illustrated in Fig. 2 which takes an aberrated image as input and outputs an image in which each MB is restored to its non-aberrated appearance. It consists of stacked convolutional layers that extract local spatial features associated with skull-induced aberration, followed by residual connections to facilitate stable optimization while preserving fine-scale MB structure [21]. The network is expected to learn the distribution of aberrated MBs at different locations and generate corrected MBs correspondingly under the guide of ground truth. The generator is a two-dimensional, fully convolutional network with a single-channel log-compressed input, and the discriminator is a patch-based network [26] with four 4×4 stride-2 convolutions (BatchNorm, LeakyReLU) followed by two stride-1 4×4 convolutions, as illustrated in Fig. 2. Mean squared error (MSE) loss was used to encourage agreement between the corrected MBs and the corresponding ground-truth MBs:

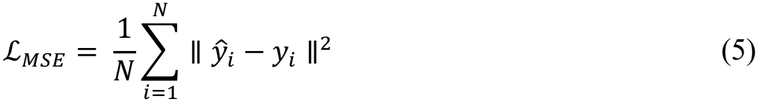

where *N* is the number of samples in each batch, *y*_*i*_ is the ground truth, and *ŷ*_*i*_ is the network prediction of the *i*th sample respectively. This loss promotes accurate recovery of MB contrast and spatial extent guided by the ground truth.

**Fig. 2.**
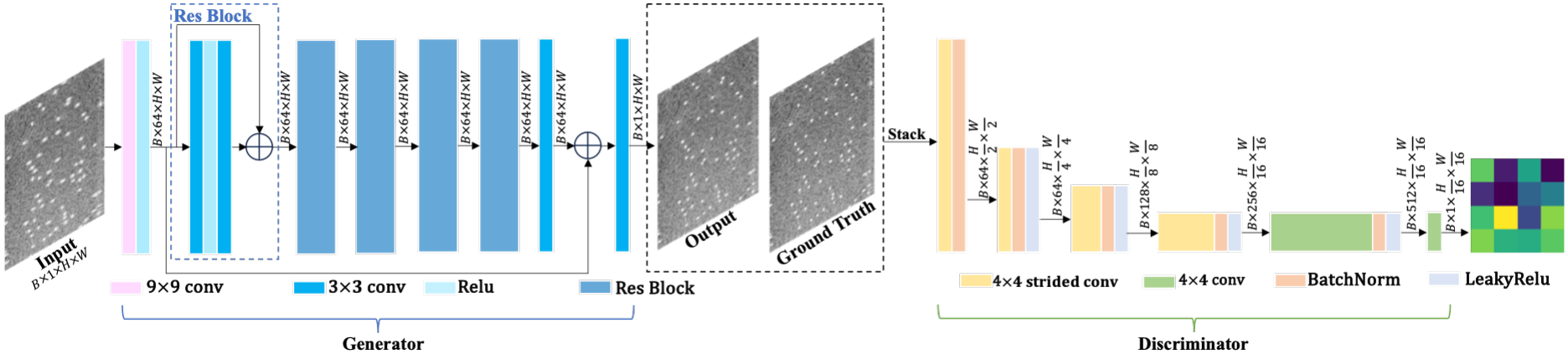
Structure of the proposed phase aberration correction network and the discriminator. The stack of convolution blocks enables local information extraction, while residual structure preserves gradient. The discriminator was only introduced for training process.

However, a location can hold several MB images, so the target at one location is not unique. MSE alone would penalize corrections that are physically plausible but differ from the sampled target. We therefore added a discriminator that judges whether a corrected MB looks like a real non-aberrated MB. Since skull-induced aberrations introduce spatially varying local distortions, patch-level discrimination was employed to independently evaluate different image regions, thereby encouraging accurate restoration of location-dependent MB characteristics. The discriminator was trained to distinguish network outputs from ground-truth using the least-squares GAN [27] objective:

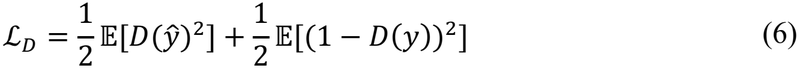

where *D*(·) represents the discriminator network and E[·] denotes the average over all elements of the discriminator output score map and the mini-batch. Similarly, the generator (the corrector network) was trained under both MSE loss and GAN loss. As a result, the loss function in (5) is now updated:

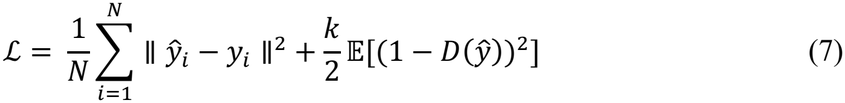

The additional term in (7) is the additional GAN loss, where *k* balances pixel-wise fidelity and distributional realism and was empirically set to 2 in this work. Overall, the MSE term supervises the network with a reference that actually occurred at that location. Outputs that add structures absent from the target, or distort existing ones, therefore increase the pixel-wise loss, and the adversarial term only encourages realism within this constraint.

The training was run on an Nvidia RTX A6000 for 60 epochs under Adam optimizers with learning rate set to 0.00002 and batch size set to 4. A total of 3,000 synthesized images were generated by assembling MB pairs using the MB banks, with 2,500 used for training, and 500 used for testing.

### In vivo ULM Imaging

The *in vivo* study was conducted on 3 mice of age 12,14 and 16 weeks (C57BL/6J, male) respectively. For each mouse, the scalp was removed while the skull remained intact for initial acquisition. All surgical procedures were performed under the anesthesia of 1.5% isoflurane, with a heating mat stabilizing body temperature throughout the experiment. Lumason MBs were injected intravenously at a fixed rate of 20 uL/min controlled by a syringe infusion pump. The *in vivo* data was acquired by a L22-14vX transducer with a central frequency of 15.625MHz and a transmit voltage of 20V through the bregma region using the Verasonics vantage NXT 256 system. The images were collected at a post-compounding frame rate of 1000Hz with five-angle compounding (−2°, −1°, 0°, 1°, 2°) and 100% bandwidth sampling. Each acquisition consisted of 200 data blocks containing 800 frames. All the animal experiments in this study were approved by the Institutional Animal Care and Use Committee (IACUC) at Duke University.

ULM reconstruction followed a standard processing pipeline [8] consisting of clutter filtering, directional filtering, MB localization, and MB tracking. Clutter filtering was performed using singular value decomposition (SVD) [8], [28] to suppress stationary tissue and skull signals. For each dataset, the SVD threshold was selected individually based on the elbow point of the singular value spectrum [29] to account for variations in signal strength and skull-induced attenuation. Directional filtering [30] was applied to separate MB signals into positive and negative frequency components corresponding to opposite flow directions. For each flow direction, MB signals were detected by using correlation of their signal with a PSF template [24], [31]. A correlation threshold of 0.65 was then applied to suppress false detections. Detected MB locations were subsequently linked into trajectories using the Hungarian algorithm [31]. To remove short, noise-induced tracks, a minimum track-length threshold was applied to each reconstruction. Because phase aberration lowers MB detection sensitivity and fragments true vessel tracks, a stringent threshold would discard real vasculature from uncorrected data, so the threshold was set separately for each method: 20 frames for uncorrected data, 25 frames for coherence-corrected (see next section) data and 36 frames for DL-corrected data. The minimum track length for each method was chosen so that all methods retained a similar number of tracks per block (mean ± SD over 120 blocks sampled from *in vivo* data of different age groups: 422.32 ± 32.06 for uncorrected, 463.18 ± 28.743 for coherence-corrected and 420.40 ± 34.47 for DL-corrected data), so that differences between the reconstructions can better reflect track quality rather than track quantity.

Before ULM processing, the pixel spacing was λ laterally and λ/2 axially. DL PAC was applied between directional filtering and localization. The directionally filtered IQ data were envelope detected, normalized to the maximum then converted to dB and clipped to −60–0 dB, then resized and split into blocks of 768 × 256 × 100 to fit GPU memory limit. The corrected images were restored to the original resolution and reassembled into the 800-frame sequence. The same localization and tracking steps were then applied.

### Comparison Method: Coherence-Based Correction

Coherence-based phase aberration correction using cross correlation [13] was implemented as a comparison method for benchmarking. The received radio frequency (RF) data were upsampled by a factor of 8 and filtered with SVD to remove skull and tissue signals, then beamformed with the DSIQ beamformer [32] to localize the MBs. For each localized MB, the expected arrival time at every transducer element was computed from its position, and the MB’s parabolic wavefront was extracted and aligned across channels cropped by a fast-time window of length 480 samples after upsampling. The delay error of each channel relative to a reference channel (the element with the shortest time of flight) was estimated from the peak of their coherence which were aggregated into the aberration profile at the MB location. Delay errors estimated from the MBs detected across 800 frames were aggregated at each MB location to obtain spatially variant delay profiles across the receive aperture, and averaged when multiple profiles were available at the same location [13]. The resulting aberration profiles across the receive aperture were then incorporated into the beamformer. To avoid enhancing noise, a delay correction was accepted only if it increased the MB’s coherence [7]. This approach assumes that the phase aberration varies spatially across the imaging field and transmit angles.

## Results

### Performance of in silico and ex vivo phase aberration correction

The network was first evaluated using the *in silico* test dataset in which paired aberrated and non-aberrated MB images were consistent with the training data. Representative examples from the synthesized test set are shown in Fig. 3(a). White circles highlight overlapping MBs, which are inherently more challenging to resolve and frequently occur in *in vivo* imaging. As indicated, DL correction consistently improves PSF sharpness and contrast in these regions. Table I summarizes the quantitative resolution statistics of aberrated MBs (No PAC), MBs after DL correction, and non-aberrated MBs (ground truth). MB resolution was quantified using the full width at half maximum (FWHM) measured in both lateral and axial directions in Table I. Compared with aberrated MBs, DL correction substantially reduced both lateral and axial FWHM, approaching the values measured for non-aberrated MBs.

**Fig. 3.**
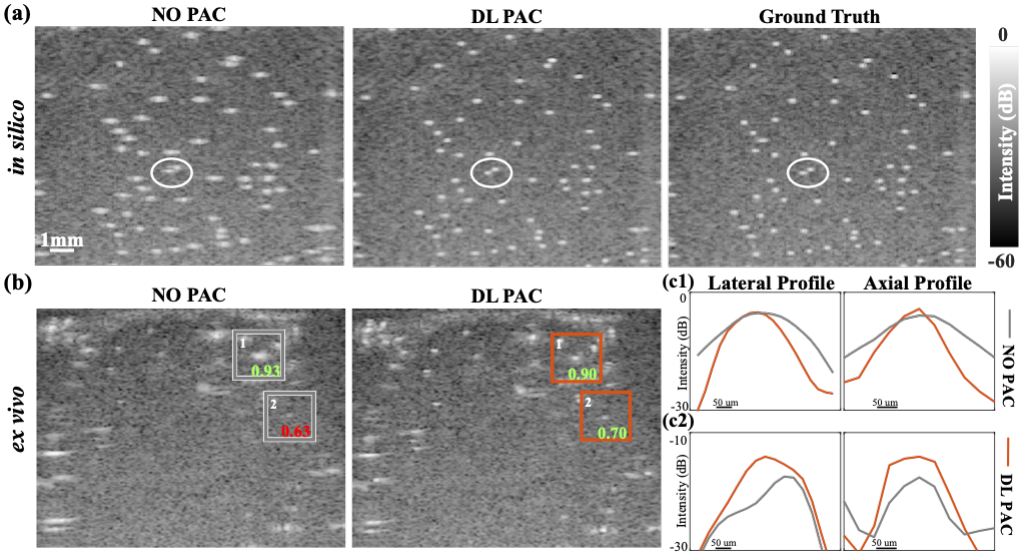
Network correction results. (a) *In silico* dataset. White circles indicate overlapping MBs. (b) *Ex vivo* dataset. Examples of corrected and non-corrected MBs are highlighted by gray and red boxes, respectively. The numbers at the bottom-right corners denote the cross-correlation coefficients with the PSF template used for localization; green values indicate successful detection, whereas red values indicate misdetection. (c1-c2) Lateral and axial intensity profiles of the MBs in patch 1 and patch 2 in (b), respectively.

Specifically, the mean lateral and axial FWHM (in wavelengths) decreased from 2.63 to 2.26 and from 1.68 to 1.42, respectively, compared with ground-truth values of 2.23 and 1.34. Paired t-tests revealed statistically significant reductions in lateral and axial MB FWHM after DL correction (p < 0.01). In addition to reducing the mean FWHM, DL correction also slightly reduced the standard deviation of the FWHM *in silico*. Under the localization parameters used for *in vivo* ULM reconstruction, DL correction further reduced the mean localization error by 3.44 µm and decreased the missing detection rate by 12.8% compared with the aberrated input, indicating that DL PAC improves the accuracy and sensitivity of MB localization, which is critical for the completeness and resolution of the reconstructed ULM image.

To evaluate performance on experimentally acquired frames containing realistic MB clusters, the network was further tested on *ex vivo* MB scans acquired beneath an intact mouse skull. Although aberrated MB patches extracted from these scans were used to construct the MB bank, the network did not encounter these specific frames during training. In contrast to the *in silico* dataset, these *ex vivo* images contain more realistic MB clusters, which were intentionally excluded during MB bank construction. An example frame before and after DL PAC is shown in Fig. 3(b), where the overall intensity and resolution of MBs are increased. Specifically, in Fig. 3(c1-c2), the improvement of lateral and axial profiles of two MBs marked by boxes shows two trends: the improvement of MB resolution for the MB in patch 1, and the enhancement of contrast for the MB in patch 2. Specifically, the missed MB in patch 2 was detectable after DL PAC. Table II confirms this trend: DL PAC significantly reduced the mean lateral and axial FWHM (p < 0.01) from 2.44 to 2.25 (in wavelength) and from 1.58 to 1.40, respectively, approaching the values of MBs imaged without the skull (2.21 and 1.38). Coherence-based correction yielded a similar improvement (2.27 and 1.44). These results indicate that the network performs well on experimentally acquired aberrated data, including frames with realistic MB clusters, and recovers resolution to a level comparable to aberration-free imaging.

### Fidelity of in vivo ULM Reconstruction

The *in vivo* study was conducted on mice aged 12, 14, and 16 weeks, to evaluate the consistency of the network performance across different age groups. Bidirectional ULM images reconstructed from the original data, coherence-based correction, and DL-based correction are presented for comparison in Fig. 4(a). As indicated, the area of regions affected by severe skull-induced acoustic shadowing increases along the age, indicating different skull conditions. In Fig. 4(a), blue and orange vessels correspond to bloodstream flowing toward and away from the transducer respectively (color scale in arbitrary units). Although both correction methods partially recovered vessels affected by shadowing and aberration (yellow arrows in Fig. 4(a)), DL PAC consistently revealed additional vascular segments with improved contrast and continuity, as shown in the zoomed-in patches in Fig. 4(b). These examples highlight three recurring improvements achieved by DL correction: recovery of missed vessels (Patch 2,3,5-9 and 12), enhanced connectivity of fragmented vascular segments (patch 4,10 and 11), and correction of locally distorted vessel morphology (patch 1). While both coherent PAC and DL PAC preserved similar global vascular patterns, DL correction generally produced vessels with greater continuity and clearer delineation.

**Fig. 4.**
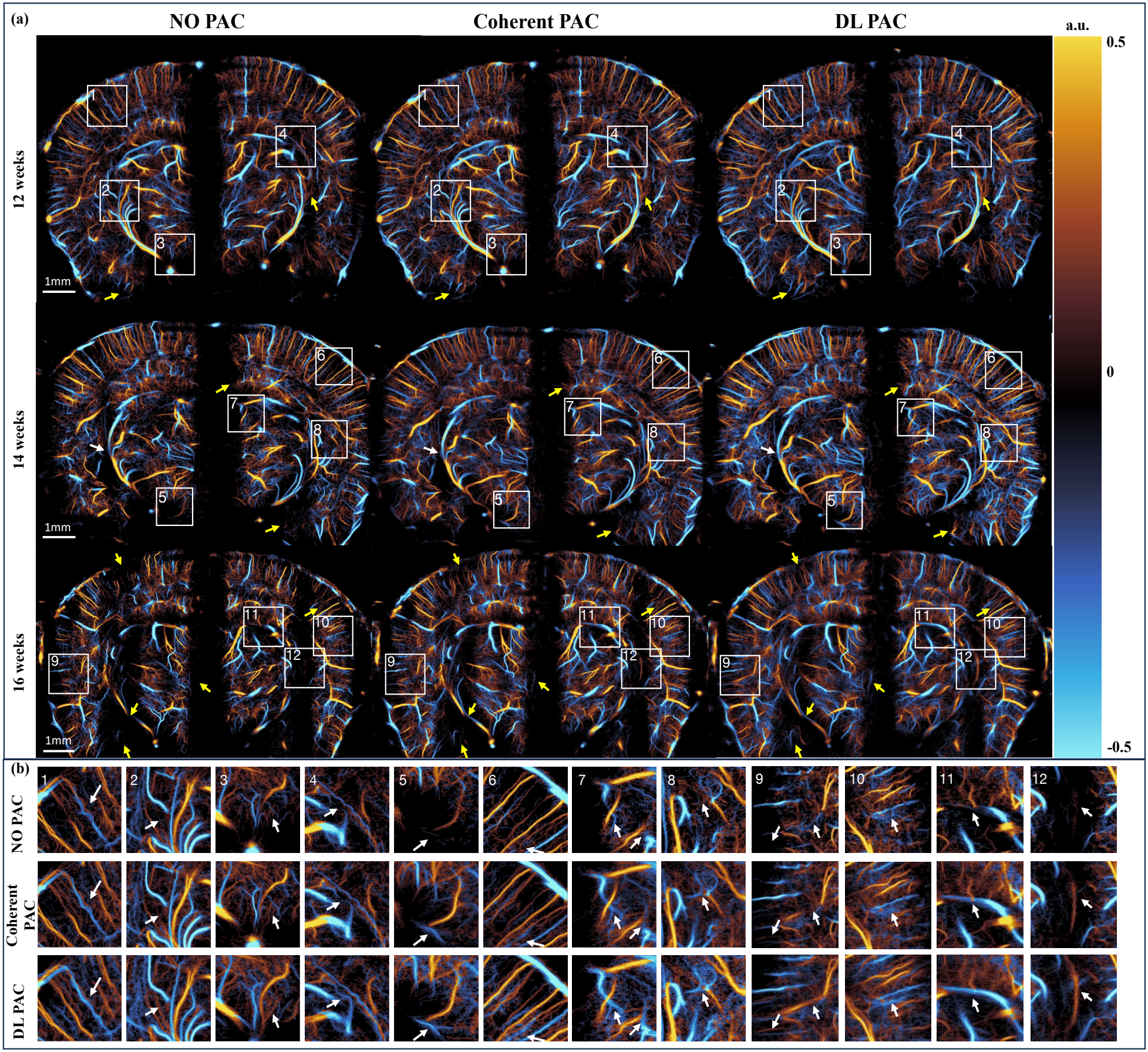
In vivo ULM reconstructions in mice aged 12, 14 and 16 weeks, imaged through the intact skull. (a) Reconstructions without correction (No PAC), with coherence-based PAC and with DL PAC. Color indicates flow direction (blue: toward; orange: away from the transducer). Yellow arrows mark shadowed regions that were partially recovered. (b) Zoomed-in views of the numbered regions in (a); white arrows mark vessels that are more complete or better resolved.

A case study demonstrating how the localization improvement achieved by DL PAC further enhances the completeness of ULM reconstruction is presented in Fig. 5(a). The vessel indicated by the red box exhibits noticeably improved continuity after DL PAC. Fig. 5(b) presents a single-vessel tracking example. From frame 422 to frame 537, the corrected results produce a continuous MB track across consecutive frames, whereas the results without PAC contain fragmented tracks. The improved vessel visibility after correction is further demonstrated by the cross-sectional profile shown in Fig. 5(c). Fig. 5(d) presents the localization results of individual MBs, where red crosses indicate valid detections. The figure shows missed detections without PAC, which leads to fragmented tracking results, while DL PAC enables more consistent MB localization and tracking. The single-track level improvement further contributes to more complete vascular structure reconstruction, as demonstrated by the saturation curves for different ages in Fig. 5(e).

**Fig. 5.**
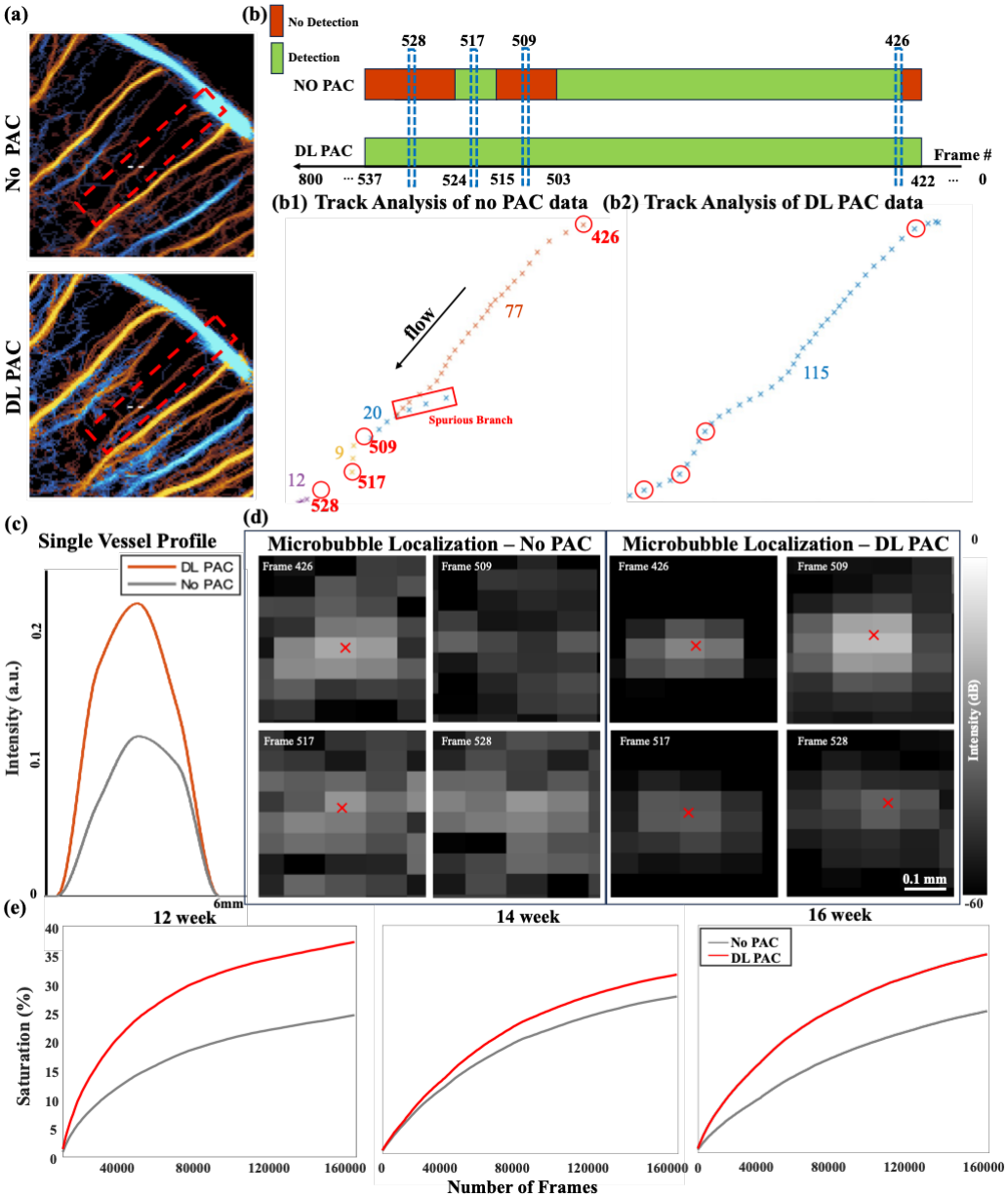
A single vessel case study. (a) Zoomed-in ULM patches with and without DL PAC. The red box indicates the vessel analyzed in (b). (b) Frame-wise MB localization along the selected vessel. Green and red segments denote detected and missed localizations, respectively. (b1)–(b2) Single-vessel track analysis based on temporal localization results (each cross represents detection in three frames) for No PAC and DL PAC, respectively. Red numbers mark the key frames for comparison. Other colored numbers indicate track lengths. (c) Cross-sectional intensity profile along the white dashed line in (a). (d) Representative MB localizations in selected frames marked in red in (b1-b2). Red cross marks the localization results. (e) Saturation curve through ULM reconstruction. DL PAC gives better coverage.

Table III presents the result of Fourier ring correlation (FRC) [33] analysis. DL correction improved the estimated resolution by 9.11%, 2.76%, and 10.96% for mice aged 12, 14, and 16 weeks, respectively, while coherence-based correction improved the resolution by 9.46%, 0.34%, and 7.66%. These results indicate that DL PAC provides comparable or greater resolution enhancement across datasets (mean improvement 7.6% versus 5.8% for coherence-based correction; one mouse per age group). The DL gain was largest at 12 and 16 weeks and smallest at 14 weeks, while coherence-based PAC also gained little at 14 weeks, which suggests that this dataset is intrinsically more difficult.

### Flow Velocity Study

Apart from structural information, the tracking of MBs provides measurements of blood flow velocity, which is an important functional biomarker. A comparison of the resulting velocimetry maps is given by Fig. 6(a). As illustrated, velocity maps obtained after DL correction appear to be smoother and clearer compared with those derived from original data and after coherence-based correction. Twelve representative zoomed-in patches are presented in Fig. 6(b) to further illustrate these differences. Specifically, patch 1,3,5,7 and 9 correspond to cortical areas containing dense vascular structures. In such regions, the tracking algorithm may erroneously associate MBs from adjacent vessels if MB localization is severely affected by phase aberration-induced missed detection, leading to thin, artificially bright branches in the velocity maps which corresponds to possible false linking. These artifacts are substantially reduced in DL-corrected results, where fewer spurious branches are observed. Besides, in patch 5,6,9 and 12, both original and coherent corrected velocimetry maps have smearing areas possibly caused by repeated false, short tracking, which were mitigated after DL PAC.

**Fig. 6.**
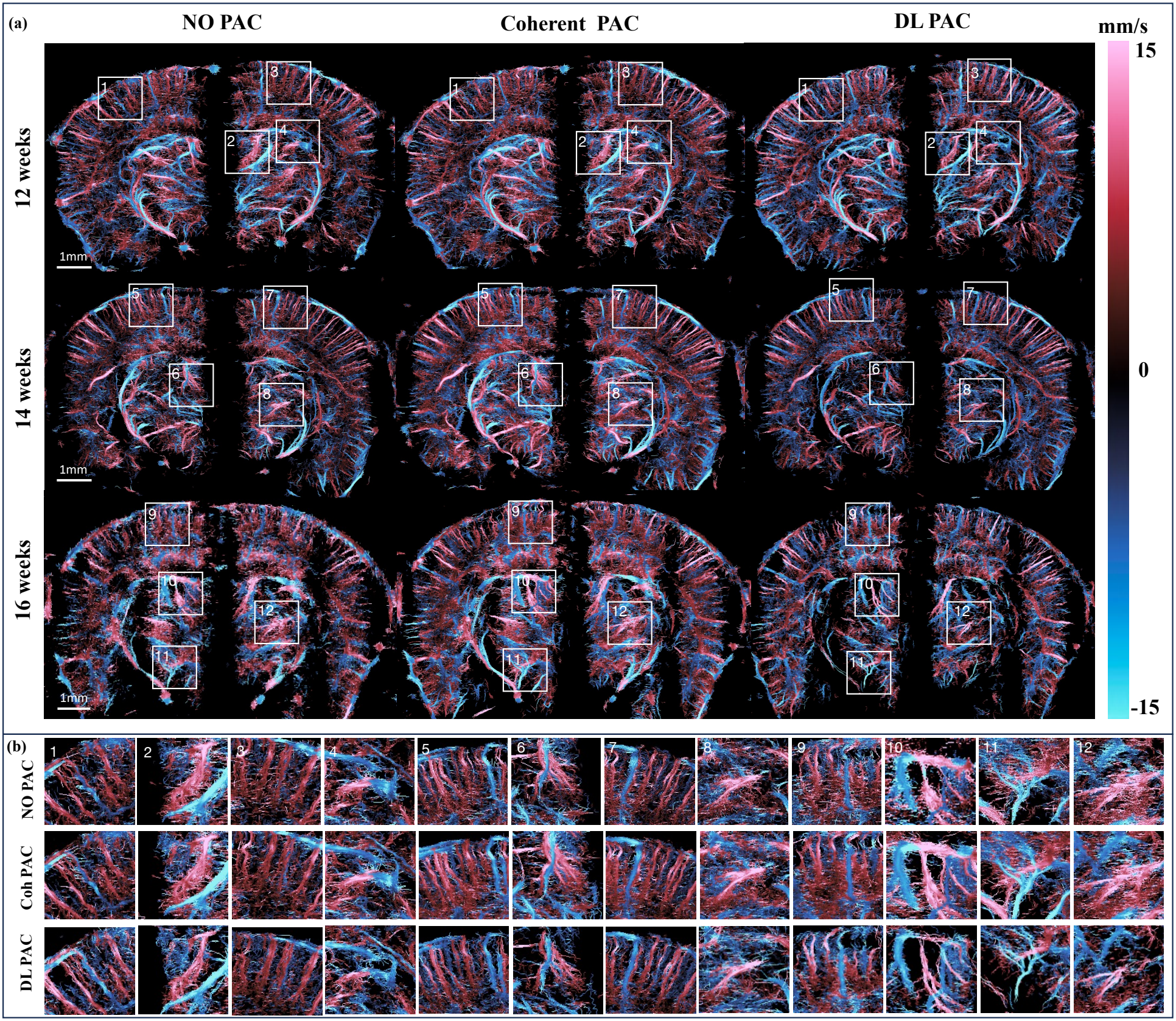
Flow velocity measurements from the *in vivo* studies of ages 12, 14 and 16 weeks. (a) Flow velocity maps of No PAC, coherent PAC and DL PAC results. (b) Zoomed-in patches of velocity measurement. DL correction shows clearer velocity measurements.

A representative local velocity-map case study is presented in Fig. 7(a) to demonstrate how short, false tracks lead to the smearing velocity map and how DL PAC mitigates the problem. As demonstrated, compared with the no-PAC, the final velocity map obtained after DL PAC exhibits more continuous and structurally consistent flow patterns. To further evaluate the influence of tracking continuity on flow visualization, Fig. 7(b) compares the velocity-map appearance under different accumulation-frame settings. When only 32000 (20% of total frames) were accumulated, the short and noisy tracks reduce the clarity of the vessel structure, an effect that is greatly mitigated after DL PAC. Single frame tracking analysis is presented in Fig. 7(c). The results demonstrate that DL PAC produces longer and more continuous MB trajectories, whereas the no-PAC results contain fragmented tracks that easily lead to spurious branches. These results show that DL PAC maintains clearer vascular flow structures even under reduced accumulation conditions.

**Fig. 7.**
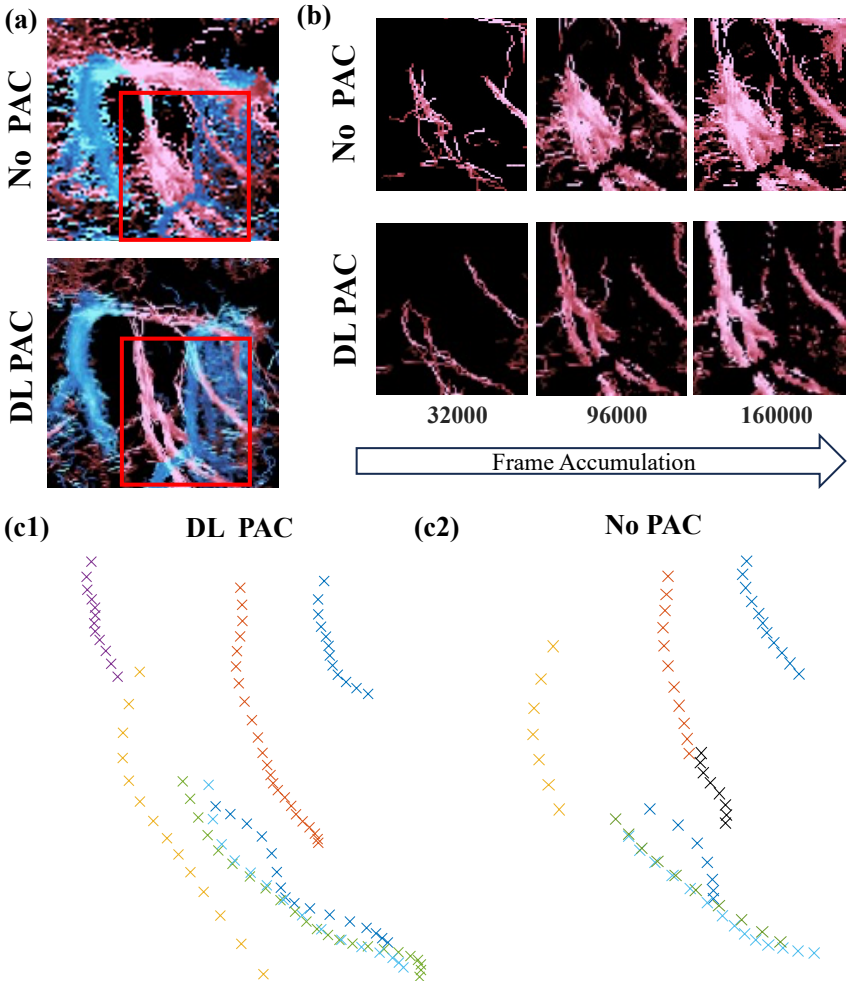
Effect of tracking continuity on velocity maps. (a) Zoomed-in velocity maps without and with DL PAC; the red box marks the region shown in (b). (b) Velocity maps reconstructed from 32k, 96k and 160k accumulated frames (20%, 60% and 100% of the data). Short noisy tracks reduce clarity in the No PAC maps. (c1–c2) Tracks of several vessels for DL PAC and No PAC, respectively (each cross marks three frames).

Overall, the results indicate that the enhanced localization accuracy and consistency achieved by DL PAC translated into more stable and interpretable *in vivo* velocimetry maps.

## Discussion

This study investigated the use of a deep learning framework for phase aberration correction in transcranial ULM imaging, enabled by the data synthesis based on MB banks with realistic aberration information, without dependency on physical models or distributional assumptions. The data synthesis pipeline preserves realistic aberration information at individual MB level, incorporating processing steps such as normalization and alpha blending to generate physically plausible and diverse training samples. The proposed approach was evaluated on *in silico, ex vivo*, and *in vivo* datasets and compared with conventional phase aberration correction based on coherence. In the *in silico* and *ex vivo* datasets, the DL PAC restored the spatial resolution of individual MBs to levels comparable to non-aberrated references, resulting in improved localization accuracy and detection sensitivity, which in turn translated into enhanced ULM image quality in *in vivo* studies.

The network trained according to the proposed approach was validated on datasets of sequentially increased complexity. First, the network was preliminarily validated on the *in silico* dataset to understand the learning ability of the network. These results demonstrate that the network is capable of improving the MB imaging resolution. Next, the network was validated on an *ex vivo* dataset which eliminated signal contributions from tissue while preserving the skull signal and MB clusters that were not present in the training set. The network effectively improved MB resolution, with a 7.8% reduction in lateral FWHM and an 11.4% reduction in axial FWHM, similar to the 7.0% and 8.9% achieved by the coherence-based method. Together, these results show consistent performance on experimentally acquired frames containing MB clusters that were absent from the training set.

Finally, the performance of the proposed method was evaluated using in vivo murine models across multiple age groups. Compared with uncorrected imaging and coherence-based PAC, the proposed DL PAC consistently improved the visualization of vascular structures and the spatial resolution of ULM images. As shown in Fig. 5, DL PAC enhanced MB signal intensity and detectability, facilitating the reconstruction of longer and more continuous MB tracks rather than fragmented track segments. These improvements resulted in more complete vascular networks with enhanced vessel continuity and reduced fragmentation. Beyond structural reconstruction, DL PAC also improved the quality of flow velocity mapping. In regions of dense vasculature, phase aberration can compromise MB detection and tracking, leading to incorrect associations between MBs across frames and consequently producing spurious vessel branches and unreliable velocity estimates. By improving the detectability of weak MB signals, DL PAC reduced the formation of false trajectories. Consequently, the resulting velocity maps exhibited clear vascular structure and fewer artificial branches compared with the uncorrected and coherence-based approaches (Fig. 6). An additional case study further demonstrated that DL PAC reduced spurious short tracks associated with noise while promoting longer and more consistent MB trajectories. Collectively, these findings suggest that effective phase aberration correction is essential for both improving structural ULM reconstruction and enhancing the reliability of quantitative flow analysis.

A possible limitation of the proposed work lies in the need to construct the MB bank according to the experimental setting. The acoustic appearance of MBs, as well as the characteristics of phase aberration, can vary significantly with factors such as transducer frequency, bandwidth, pulse sequence design, imaging depth, skull thickness, and species-dependent anatomical structure. These variations alter both the spatial–temporal signatures of individual MBs and the statistical distribution of aberration patterns. Overall, the proposed method is well-suited for applications with consistent imaging hardware and acquisition parameters. For scenarios involving significant changes in imaging configuration or biological conditions, retraining or fine-tuning would likely be necessary to maintain optimal performance of the network.

## Conclusion

This work demonstrated a dataset synthesis approach for realistic skull-induced phase aberration in transcranial imaging for deep learning network training. The trained network improved vessel resolution and recovered originally obscured vasculature, while yielding velocity maps with less spurious branches and clearer structural information. These results support the plausibility and effectiveness of the proposed data construction pipeline, which enables a learning-based PAC of spatially dependent artifacts and may improve the potential of ULM as a future clinical tool enabling both diagnostic clarification and pathophysiologic insight.

